# exploreSE: interactive exploration of RNA-Seq data in the context of human genetic evidence

**DOI:** 10.64898/2026.11.25.769159

**Authors:** Jasper Spitzer, Carolyn Krause, Laura L. Maniezki, Sebastian Zimmer, Norbert Gerdes, Markus M. Nöthen, Gunther Hartmann, Susanne V. Schmidt, Maximilian Billmann

## Abstract

RNA-seq is a central technique for basic and translational biomedical research. While processing and initial analysis are often performed by technology platforms or more specialised analysts, the interpretation and downstream tasks require wet-lab or clinician scientists. We present exploreSE, an R package and Shiny app that helps these scientists make choices about central research questions, results interpretation and follow-up experiments, once a data analyst made the prior statistical choices. Scientists with minimal computational training can explore their data’s description, both through dimensionality reduction and expression plotting, investigate and interpret differential expression analysis results, compare effects across results, and integrate their findings in the context of human genetic evidence, i.e. genes implicated by genome-wide association studies, rare-variant burden analyses and monogenic forms of disease.

## Introduction

With the rise of sequencing technologies, mRNA sequencing is becoming a routine task performed in most molecular biology laboratories, creating dependencies on data analysts. In translational biomedical research, patient populations with a shared phenotype can be profiled using multiple data modalities to help generate mechanistic insight into the underlying pathology (1). In the exploration of possible mechanisms, relating candidate genes to relevant genetic evidence often is key for interpretation and follow-up experimentation.

While statistical methods to analyse RNA-seq data are largely established, their careful application and critical evaluation of results remains a current bottleneck. Pipeline repositories like NFcore and snakemake workflows as well as platforms like Galaxy contribute to the increasing standardisation (2,3). The general workflow consists of read QC, alignment (or pseudo alignment), quantification, normalisation and differential expression (DE) analysis (4). Altough there are choices within this workflow, processing can be mostly automated for a given data modality.

Interpretation of results typically follows the statistical analyses to translate numerical results into actionable biomedical insights. Biological subject matter experts, scientists and clinicians rarely view and interpret a sequencing project on its own. Instead they design experiments with specific questions in mind and prior results at hand. For high-throughput experiments such as bulk-RNA sequencing, the interpretation of results with the help of existing biomedical knowledge is essential. This is often done with existing knowledge data bases (e.g. gene ontology (GO) or the molecular signature data base (MsigDB)) (5,6), or can be derived from (meta-) analyses from resources such as the UK biobank (7) or All of Us (8). In translational research, the latter genetic evidence is key to contextualize investigated clinical cohorts of experimental samples, and identifying relevant risk factors and potential treatment options (9,10). Together, translational research projects typically combine different expertise where complex data analyses need to be seamlessly communicated across borders of those areas of expertise.

We present exploreSE, an interactive Shiny app and R package designed to facilitate discussion and presentation of RNA-seq analysis results. Integrated into the Bioconductor ecosystem, it offers a straightforward way to share and discuss results with analysts, collaborate with scientists and clinicians, and include human genetic evidence in the analysis as well as interpretation early on, identifying and highlighting relevant biology.

## Material and Methods

### Implementation

Embedded in the Bioconductor (11) ecosystem, exploreSE makes heavy use of the ecosystem’s infrastructure and data classes. By default, the app accepts and recognises any `SummarizedExperiment` derivative, such as `DESeq2Experiment` or `SingleCellExperiment`. The application makes use of the data’s rowData to access various gene identifiers, the `colData` to split samples into groups for expression plots and colour overlays and the counts or assay slots to retrieve the mRNA count information.

The app is agnostic to the method of DE analysis or functional enrichment testing, as any type of table can be supplied: The most straightforward implementation is the use of the `DeeDeeExperiment` (12) class, as its containers, for both DE analyses and functional enrichment analyses (FEA) as well as their link within the data structure, make storage and retrieval simple (within the `DeeDeeExperiment` class, naming of columns is standardised, accounting for different DE formats). The DE calculations can also be stored in the objects metadata under the “de_results” slot with their respective names. The containing data is forced into a data frame class using `as.data.frame.` Here, the columns “log2FoldChange” and “padj” are expected for the effect size and adjusted p-value respectively. FEA results can be stored in the “fe_results” slot as a `list` with the same name as a DE result, thus creating the link between them.

The app does not implement any way to calculate DE, but for convenience it includes a way to test for overrepresentation of GO terms via the function *get*.*gos*, a wrapper around GO enrichment implemented in the clusterProfiler (13) package.

Built primarily as a tool of exploration, the Shiny framework in its interactivity facilitates the presentation and discussion. The `SummarizedExperiment` (or derivative) is stored as a `ReactiveValue` and is used for all visualisations and exports. All tables within the app can be exported and saved, as can the generated plots.

### mRNA-Seq analysis

Data were downloaded from the sequence read archive, project numbers PRJNA1347379 and PRJNA1251826. Reads were trimmed using Cutadapt via Trim Galore (14), with parameters -q 30 and --stringency 5, aligned to the human transcriptome (genome version hg38) using Salmon (15) with the parameters -minScoreFraction 0.5 and -numGibbsSamples 20. Transcript-level counts from Salmon were aggregated to gene-level using tximport (16), with RefSeq annotation via tximeta (17). Count data was analysed for differential expression using DESeq2 (18). Genes were filtered prior to analysis, retaining genes with a minimum expression of ≥ 10 counts in at least 7 samples. Expression normalisation was performed using DESeq2.

### Data and Code availability

The code of the R package is found on github (github.com/jaspitzer/exploreSE; development version) and Bioconductor (bioconductor.org/packages/3.24/bioc/html/exploreSE.html; stable version). The data used in this manuscript has been published before and is available in the sequence read archive under the project numbers PRJNA1347379 and PRJNA1251826. Only samples from whole aortic valves, both tricuspid and biscuspid aortic valve stenosis (AVS), and tricuspid aortic regurgitation (AR) were used. An instance of the Shiny app, together with data described in this manuscript is hosted here: https://jaspitzer.shinyapps.io/explorese_app/. Please note the performance is mostly dependent on the hosting and larger instances will have increased performance.

### Genetic risk factors

To contextualize users’ differential expression results, we compiled eight gene sets representing established genetic evidence for aortic valve and aortic disease. These sets can be displayed in the “Context” tab to facilitate the assessment of known genetic associations for genes of interest. Genes were taken from the source publications and included based on (i) prioritisation at a genome-wide significant locus (P < 5 × 10^-8^) in a large-scale genome-wide association study (GWAS), (ii) statistical significance in rare-variant (RV) burden analysis, or (iii) established causal involvement in a monogenic form of disease. For GWAS loci, we used the gene prioritisation of the respective publication. These approaches differed between studies and included, in varying combinations, proximity to the lead variant (nearest gene), colocalisation with expression quantitative trait loci (eQTL), expression in disease-relevant tissue, evidence from transcriptome-wide association studies (TWAS), missense variants in linkage disequilibrium with the lead variant, and integrative scores such as combined SNP-to-gene (cS2G) (19). For RV burden analyses of thoracic aortic disease, we included 80 genes reaching study-wide significance in the UK Biobank and All of Us discovery meta-analysis (Bonferroni-corrected P < 2.6 × 10^-6^ for missense and P < 1.3 × 10^-5^ for loss-of-function and combined burden tests) (20). Genes with established roles in monogenic disease were curated from the literature (21, 22).

Seven gene sets corresponded to individual traits: AVS (*n* = 261 genes) (23), bicuspid aortic valve (BAV; *n* = 44 genes) (22,24), thoracic aortic aneurysm (TAA; *n* = 101 genes) (20, 25), abdominal aortic aneurysm (AAA; *n* = 131 genes) (26), ascending aortic diameter (*n* = 82 genes) and descending aortic diameter (*n* = 47 genes) (27), and coronary artery disease (CAD; *n* = 220 genes) (28). The eighth gene set comprised 41 genes implicated in monogenic forms of heritable thoracic aortic disease (21) and BAV (22).

## Main

The exploreSE app is built as a tool for data exploration and discussions about RNA-Seq data. Integrated into the Bioconductor ecosystem (11), it uses the established `SummarizedExperiment` class and its extension `DeeDeeExperiment` (12). Experimental data and analysis results are stored in a single object that is then accessed using the app, either through a loading interface within the application, as an argument to the calling function `exploreSE()` or via passing an object from a R session. exploreSE provides an overview of the sample metadata, interactive principal component plots, performed differential expression analyses in table and volcano plot form, exploration of functional enrichment results and comparison of multiple models in an interactive fashion. After launch, the “About” tab gives an overview over the app’s functionality (**Figure 1A-C**). Throughout the use of the app, parameters like the experimental factor of interest or the relevant gene identifier can be selected in the sidebar on the left hand side (**Figure 1A**). Navigating through the app through the top bar (**Figure 1B**), desired functions can be selected, explained in detail below (**Figure 1C**).

**Figure 1:**
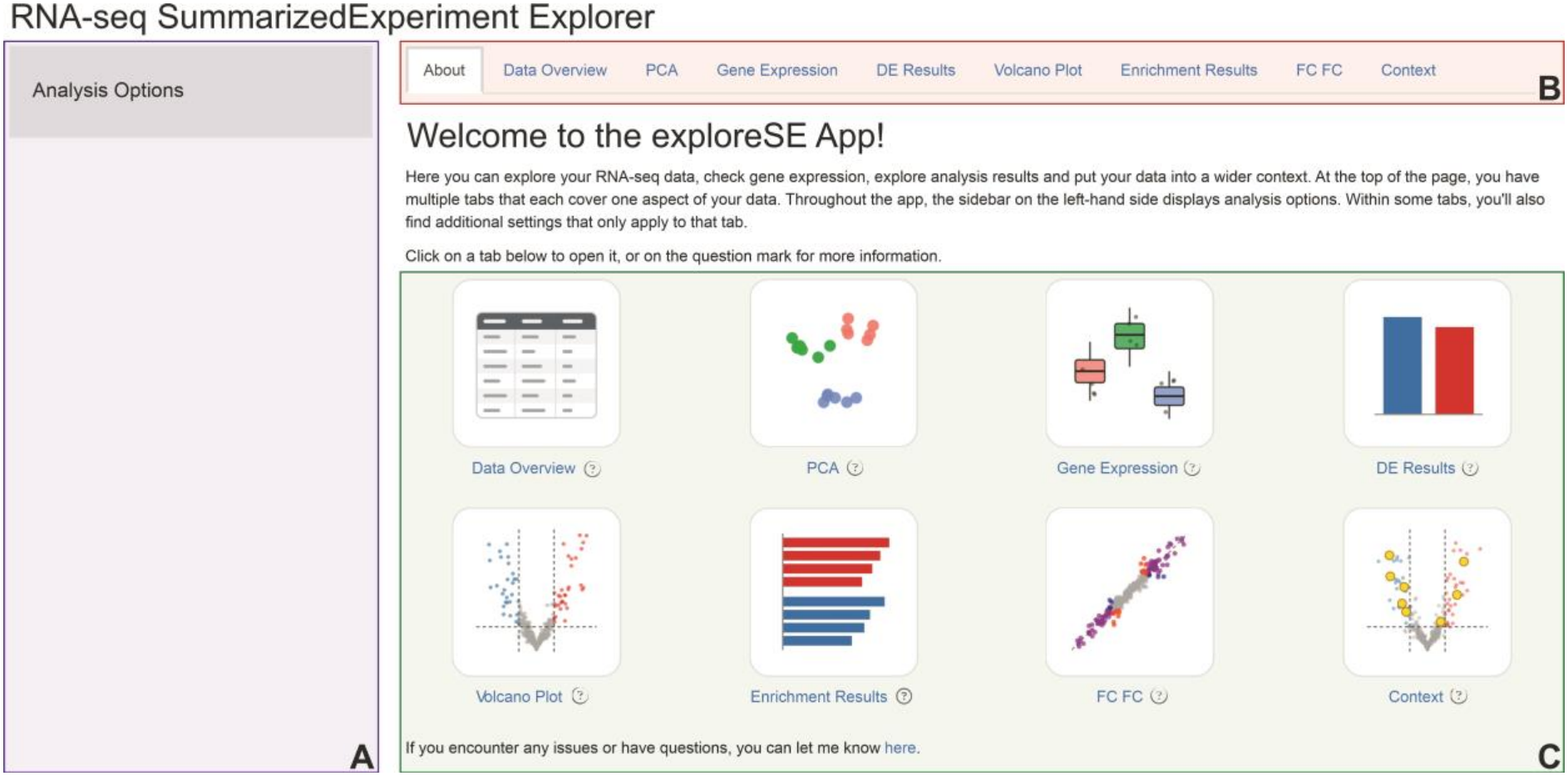
Landing page of the application after launch. When the application is launched with data loaded, th presented screen appears. (**A**) Throughout the app, the left hand sidebar shows various analysis options. (**B**) the Top bar allows navigate through the app functions. (**C**) Overview of the applications functionality; for more information on each function, the “?” icon can be clicked.

As a showcase of the app and its utility, data from a study by Brückner et al. investigating tricuspid (tAVS) and bicuspid (bAVS) aortic valve stenoses compared to AR were reanalysed (29). Upon opening exploreSE and accessing the experimental data, the sample’s metadata is displayed to provide an overview of the experiment. The table displays all information stored on the samples. In the example case, it is the patient identifier, the sample’s experimental condition as well as additional information like the sequencing run and technology of each sample.

This metadata can be used to overlay additional information over the principal component analysis (PCA), found in the app’s “PCA” tab. Categorisation of samples according to certain features by colour is enabled by the selected column from the sample metadata (**Figure 2A**). Below the PCA plot, an overview of the variance explained by the principal components is displayed. The samples in the example data set are separated by their condition along the first two principal components, but the separation is pronounced between samples from patients with AR and patients with bAVS, whereas samples from patients with tAVS are mixed throughout the groups.

**Figure 2:**
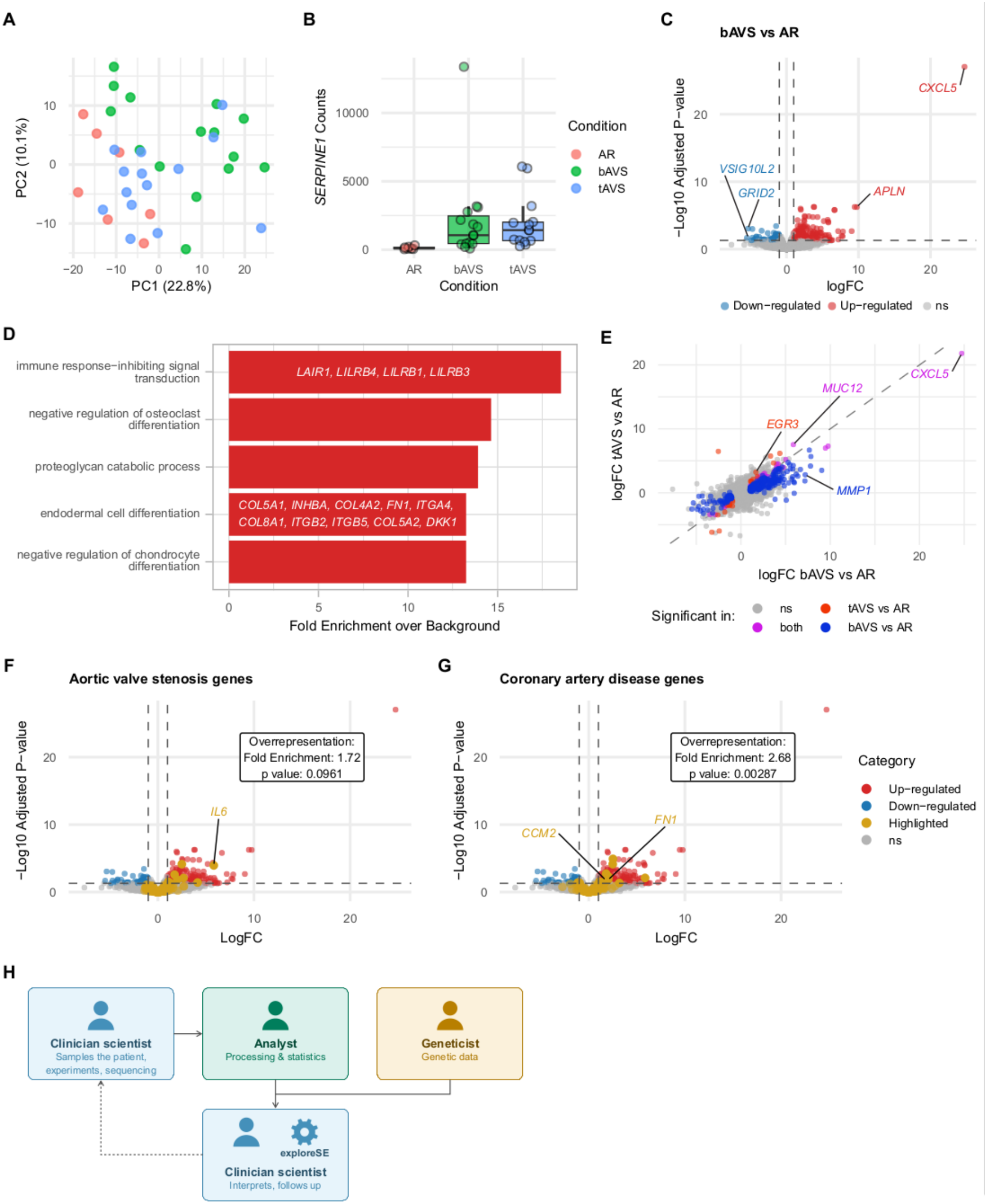
Selection of visualisations for data analysis and interpretation. (**A**) Principal component analysis of the transcriptomic data. (**B**) Plot of normalised gene expression across conditions. (**C**) Volcano plot of differentially expressed (DE) genes between the bAVS and AR conditions, top genes by log2 fold change are labelled; red points are up-regulated genes, blue down-regulated. (**D**) Bar plot of top 5 GO enrichments for the genes up-regulated in bAVS vs AR. Genes driving the enrichment are shown for selected terms. (**E**) Fold change - fold change plot for the bAVS vs AR and tAVS vs AR. Colour of the points is determined by the significance across comparisons and position by the effect size. Selected genes are labelled. (**F-G**) Genetic risk factors marked in yellow for aortic valve stenosis (23) (F) and coronary artery disease (G) overlaid over the volcano plot from (C). Insert shows statistics for overrepresentation in the up-regulated genes. Gene is considered DE with adjusted p-value < 0.05 and |logFC| > 1, overrepresentation tested with a hypergeometric test. (**H**) Scheme of the translational workflow, highlighting individual areas of expertise, with clinician scientists initiating the research and with input of both analysts and geneticists interpret data using exploreSE.

In the “Gene Expression” tab, expression levels of single genes can be visualised along a selected variable, with individual levels toggleable to either display or hide (**Figure 2B**). Below the expression plot, the expression data for the chosen gene and selected samples is displayed. For each gene of interest, all stored DE calculations are searched and displayed in a table. For example, the RNA expression of *SERPINE1*, a gene important in tissue fibrosis and TGF-β (transforming growth factor beta) signalling (30), is increased in both bAVS and tAVS samples when compared to AR samples (**Figure 2B**). Below the plot and associated expression table, there is an overview of the comparisons stored in the object in which *SERPINE1* is differentially expressed.

While the first half of the app focuses on general data description, further exploration options across the other tabs depend on DE analyses to be performed and stored in the object before the app’s launch. Multiple DE comparisons can be stored and selected using the drop-down menu in the sidebar. The “DE Results” tab provides an overview of the number of DE genes with a bar chart indicating the number of up- and down-regulated genes. The cut-offs for what is considered DE is set to the conventional adjusted p-value lower than 0.05 and a log2 fold change (logFC) larger in magnitude than 1, but these values can be adjusted. Below the plot, a table displays the test statistics for genes in the selected comparison, either filtered to DE genes only or unfiltered. This table can be exported in comma-separated values (CSV) format.

The same genes are then visualised as a volcano plot in the “Volcano plot” tab (**Figure 2C**). As already possible in other visualisation modes, the cut-offs can be adjusted. By default, the top 5 up- and down-regulated genes are highlighted by their name. In this example, the most up-regulated genes are *CXCL5* (logFC: 24.7) and *APLN* (logFC: 9.8), the most down-regulated genes are *GRID2* (logFC: -5.3) and *VSIG10L2* (logFC: -5.5). Additional genes of interest can be added and highlighted, with their own specified colour. Upon hovering over a given point, the gene identifier is displayed as well as its log2 fold change and adjusted p-value.

For each DE calculation, any number of functional enrichment analyses (FEA) can be added. In the “Enrichment Results” tab, these are displayed as bar charts with the genes behind the enrichments printed in the bars (this display can be toggled on/off on the top of the page; **Figure 2D**). These genes are the DE genes in the case of over-representation analysis (ORA; 31) or the leading edge genes in the context of gene set enrichment analysis (GSEA; 6). The threshold at which an enrichment result is considered significant and displayed can be adjusted, as well as the number of terms per FEA. The terms are ordered and selected based on their effect size, i.e. fold enrichment for ORA and enrichment score for GSEA. The top enriched GO terms in bAVS when compared to AR include ‘immune response-inhibiting signal transduction’ (FE: 18.5, GO:0002765) and ‘endodermal cell differentiation’ (FE: 13.2, GO:0035987). This observation is in line with the inflammatory dedifferentiation processes known to be associated with AVS (32).

Depending on the experimental design, comparing multiple DE analyses can highlight key differences or similarities. For these considerations, the “FC FC” tab plots the log2 fold changes of the selected model against those of another selected model. Overlaid with their DE classification from both models, this allows for model comparison (**Figure 2E**). For instance, both the bAVS and the tAVS cohorts can be compared to AR samples. While some genes, such as *CXCL5* (logFC bAVS: 24.72, logFC tAVS: 21.8) and *MUC12* (logFC bAVS: 5.87, logFC tAVS: 7.53), respond similarly, other genes are exclusive to each cohort: *MMP1* is a metalloprotease involved in endothelial permeability and its gene is induced only in the bAVS condition (33) (logFC bAVS: 7.2), whereas the gene encoding for *EGR3*, a transcription factor to valve morphogenesis, is only induced in tAVS (34) (logFC healthy: 3.22). In some experiments, it can be appropriate to use an interaction term (35) instead or a reduced model (18,36) to quantify and test a difference in effects between models.

Below the FC-FC plot, genes passing a threshold as specified at the top are listed with their log2 fold changes, their DE and effect classifications across models. This table can be exported as a CSV to explore the differently categorised genes in more depth, using visualisations like Venn diagrams and investigating the resulting gene sets for contained biology. When comparing both bAVS and tAVS to AR, the majority of DE genes are up-regulated, with 36 genes shared across AVS etiologies, 245 exclusive for bAVS and 10 exclusive for tAVS.

In addition to comparing models, the DE results can be overlaid with external gene sets, called contexts, in the “Context” tab (**Figure 2F, G**). A context can be the output of another analysis, genes linked to a phenotype by genetic studies, or members of a signalling pathway of interest. New contexts can be added ad hoc by pasting gene names or uploading a file. As an example, we use genes implicated in cardiovascular diseases, including AVS (see Material and Methods) (23). Genes from the selected context are highlighted in yellow on the DE results, with gene names and test statistics shown upon hover. In the bAVS vs AR comparison, eight AVS genes are DE, all up-regulated in bAVS (**Figure 2F**). *IL6*, a cytokine central to the immune response and inflammation, has the largest log2 fold change among them (logFC = 5.81). Below the plot, a hypergeometric test assesses the overlap between the context and the up-regulated genes as well as reports the FE (FE = 1.72) and the p-value (p-value = 0.0961). This is meant to place results in a wider biological context, not to provide a new analysis. Genes from CAD studies, such as *FN1* and *CCM2*, are also up-regulated in bAVS (28) (**Figure 2G**). We generated gene sets for vascular and cardiac diseases to reflect our research focus and the example data. However, similar collections can be curated for any biological question. Overlap with genetically implicated genes makes a candidate more plausible, but this does not show that the expression change is causal, as expression differences in diseased tissue may be secondary. Furthermore, gene sets carry no information about the direction of effect, and several of these genes (e.g. *LPA, LDLR, PCSK9*) act outside of the valve tissue. Colocalisation, eQTL or TWAS analyses can help assess whether genetically driven expression changes contribute to disease (37).

In the past, several tools were developed to support the interactive exploration of bulk RNA-seq results, but they differ in how much of the analysis they leave to the end user (**Table 1**). iSEE, originally built for single cell transcriptomics, offers a general interface for exploring any SummarizedExperiment with dynamically linked plots and code tracking (38). Its extension iSEEde embeds precomputed DE results rather than performing DE itself and adds a panel plotting the log2 fold changes of two contrasts against each other. GeneTonic likewise starts from completed analyses: it takes the outputs of quantification, DE testing and functional enrichment, and offers guided tours intended as common ground between experimentalists and analysts (39). DEBrowser and RNAlysis instead move analytical decisions into the interface. DEBrowser performs DE analysis within the app, and changing a normalisation method, cutoff or comparison redraws all results (40). RNAlysis covers the full workflow from raw FASTQ files to enrichment analysis in a code-free graphical interface (41).

**Table 1:** Comparison of interactive transcriptome software. The tools compared are iSEE (38) with its extensions iSEEde and iSEEu, GeneTonic (39), DEBrowser (40) and RNAlysis (41). Features are based on each tool’s publication and documentation (accessed November 2026). Technical expertise grades: Low: users explore results and adjust thresholds without making analytical choices; Medium: users make statistical or processing decisions, such as normalisation or choice of DE method; High: users build the analysis pipeline. Intermediate grades indicate tools between these levels. AI, artificial intelligence; DE, differential expression; GO, Gene Ontology; GSEA, gene set enrichment analysis; GWAS, genome wide association studies; KEGG, Kyoto Encyclopedia of Genes and Genomes; logFC, log2 fold change; MA, log ratio versus mean average; PCA, principal component analysis.

| **Feature** | **exploreSE** | **iSEE & iSEEde** | **GeneTonic** | **DEBrowser** | **RNAlysis** |
|---|---|---|---|---|---|
| **Technical expertise needed** | **Low:** user can adjust cutoffs & add gene lists | **Low–medium:** flexible multi-panel interface | **Low–medium:** enrichment maps and gene–gene set graphs | **Medium:** user picks normalization, DE engine, enrichment | **Medium–high:** user builds pipeline from FASTQ |
| **Technical processing & statistical analysis** | Prior to launch | Prior to launch | Prior to launch | Technical prior to launch, statistical after | After launch |
| **Main views** | DE table, volcano, PCA, per-gene plots, enrichment with driver genes | DE table, volcano and MA panels; selections linked across plots | Gene info boxes, gene set summaries, signature heatmaps | Volcano and MA plots linked to heatmaps; GO/KEGG, GSEA; optional AI assistant | Visualization, clustering, enrichment |
| **Prior knowledge for data interpretation** | Genes prioritized in GWAS, significant in RV burden analyses or literature curated; disease-specific lists can be loaded; overlaid on volcano, tested for over-representation | Overlay GO or KEGG terms over volcano plots (iSEEu) | User bookmarks genes and sets used for functional enrichment | — | Overlap with user-supplied lists, enrichments |
| **Comparing models/contrasts** | Fold change vs. fold change of two models; diverging-gene table | LogFC–LogFC panel | Two enrichment results side by side | Agreement between comparisons | Tables in parallel tabs |
| **Outputs** | Exported plot data and tables | Code for each plot | HTML session report | Tables, bookmarks, reproducibility exports | One-click analysis reports |

The exploreSE R package facilitates discussion, analysis and interpretation of data, even without explicit analytical expertise, provided that modelling choices have been made by an analytical collaboration partner prior to launching the application. It is intended as a research tool for group-level analyses. Within this framework, the methodological and statistical load is borne by the analyst and can be bracketed for the discussion of results (**Figure 2H**). One major benefit of our tool is to separate the statistical data processing from further data mining simplifying data protection. As only limited computing capacity is needed for the user, our app can run on any laboratory personal computer. When discussing and interpreting the data, wet lab and clinician scientists can utilise prior analyses, identify enriched biological processes in the “Enrichment Results” tab, check the expression of genes involved in processes of interest in the “Gene Expression” tab, and relate their results to genes implicated by human genetic studies in the “Context” tab. With this application, we provide a tool for effective collaboration between computational and wet lab or clinician scientists, and enable the input of human genetics expertise.

## Abbreviations

The following abbreviations are used in this manuscript:

AR: aortic regurgitation
AVS: aortic valve stenosis
BAVS: bicuspid aortic valve
bAVS: bicuspid aortic valve stenosis
CAD: coronary artery disease
CSV: comma-separated values
DE: differentially expressed
DEA: differential expression analysis
eQTL: expression quantitative trait locus
FC: fold change
FE: fold enrichment
FEA: functional enrichment analysis
GO: gene ontology
GSEA: gene set enrichment analysis
GWAS: genome-wide association studies
logFC: logarithmic fold change, base 2
ORA: over-representation analysis
PCA: principle component analysis
RV: rare-variant
tAVS: tricuspid aortic valve stenosis
TWAS: transcriptome-wide association studies
TWAS: transcriptome-wide association study

## Author Contributions

J.S. designed the package and implemented it.; data analysis and visualisation was performed by J.S. and C.K.; genetic analysis for risk factors was performed by L.L.M.; M.B. and S.V.S were responsible for project supervision, administration, and accomplished the funding acquisition; scientific input and advice on features has been given by G.H., N.G., S.Z., G.N., and M.M.N.; the manuscript was written by J.S. with input from all co-authors. All authors have read and agreed to the published version of the manuscript.

## Acknowledgments

We would like to thank the authors of the original Brückner et al. publication, as well as all patients involved in that study.

